# Developmental loss of Schwann cell ErbB receptor signaling causes auditory nerve hypomyelination, heminodal disorganization, and hidden hearing loss

**DOI:** 10.64898/2026.12.14.773949

**Authors:** Luis R. Cassinotti, Beatriz C. Borges, Aditi S. Desai, Gabriel Corfas

## Abstract

Many people with normal auditory thresholds struggle to understand speech in noisy areas, a complaint attributed to ”hidden hearing loss” (HHL), a pathology without a clinical test. Animal research has previously ascribed HHL to loss of inner hair cell (IHC) ribbon synapses, but we identified auditory nerve (AN) myelinopathy as an alternative cause. Mice with transient Schwann cell ablation and a model of Charcot-Marie-Tooth type 1A have HHL accompanied by disorganization of the AN heminodes, the spike-initiation sites adjacent to the IHCs. However, the signals that mediate heminode formation and regeneration remain unknown. Here we show that mice with loss of ErbB4 receptor signaling in AN myelinating Schwann cells have HHL, AN hypomyelination, reduced Pmp22 expression, and disruption of AN heminodes. Reduced ErbB signaling and increased Pmp22 dosage like in CMT1A represent opposite perturbations of myelination converging on the same heminodal defect, pointing to heminode organization, rather than myelin thickness, as a determinant of AN synchrony and to developmental myelin disorders as a substrate for HHL. Our results indicate that suprathreshold ABR peak I amplitudes and latencies merit deeper evaluation in patients with myelin disorders, who could pass standard audiometric screening, thereby implicating heminodal reorganization as an potential therapeutic target.

## INTRODUCTION

Hearing depends on sound being transduced by cochlear inner hair cells (IHCs) and conveyed to the brain by spiral ganglion neurons (SGNs), whose peripheral processes are associated with several distinct glial populations (Figure 1). Schwann cells myelinate the axons traversing the osseous spiral lamina (OSL), satellite cells envelop the somata in Rosenthal’s canal, and supporting cells surround the IHCs themselves and the unmyelinated nerve endings (1, 2). The fidelity of auditory coding, which is critical for auditory processing, depends in part on the synchrony with which SGNs fire, with synaptic, axonal and glial properties ultimately shaping the thresholds, amplitudes and latencies of sound-evoked compound action potentials.

**Figure 1:**
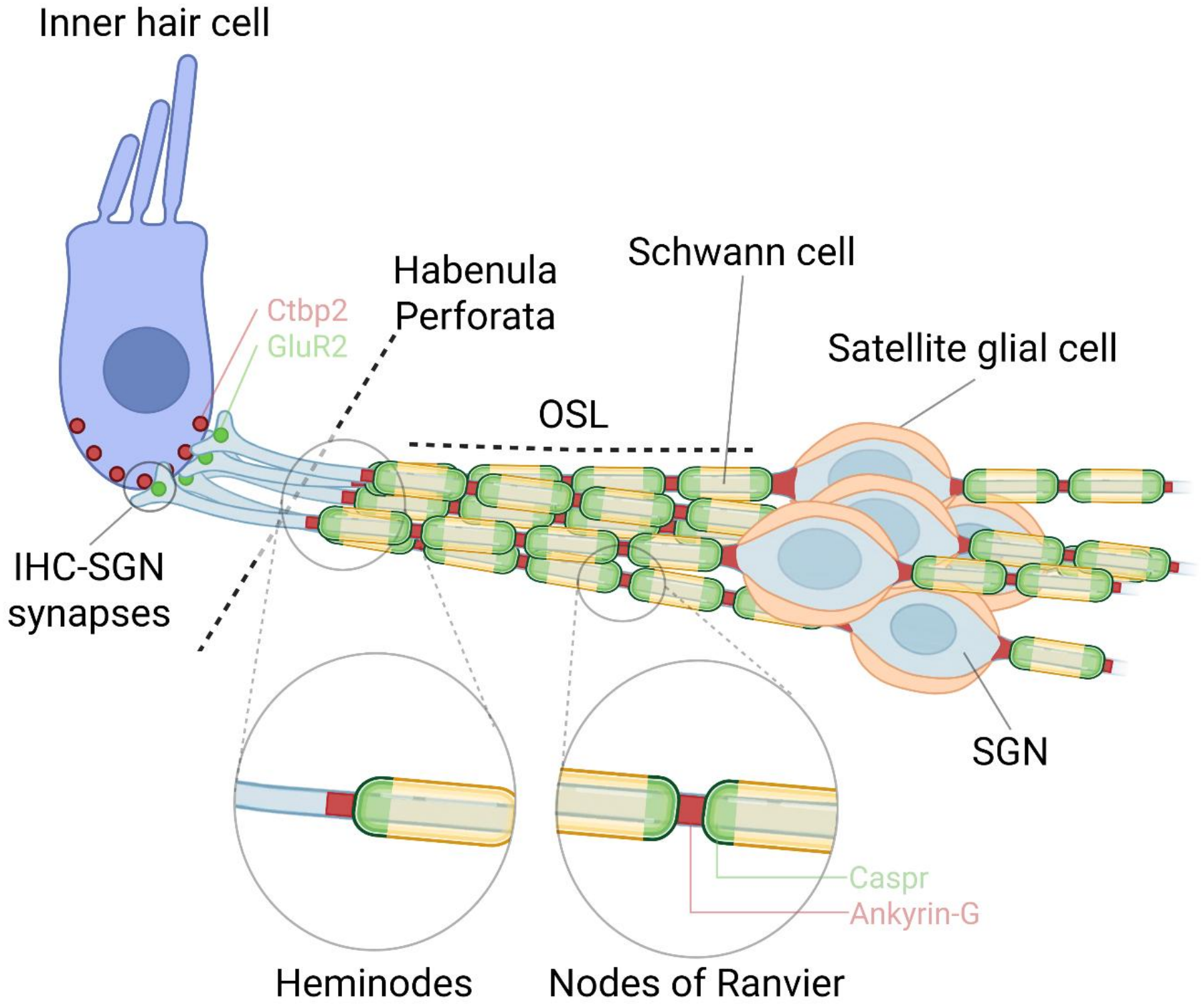
The nodes of Ranvier and the heminodes in the peripheral auditory nerve. Schematic illustration of a single inner hair cell (IHC), its associated spiral ganglion neurons (SGNs) and glia. The red circles in the basal part of the IHC represent pre-synaptic ribbons containing Ctbp2, while the green circles represent post-synaptic receptor patches containing the GluR2 glutamate receptors. The SGN peripheral axons have an initial unmyelinated segment adjacent to the IHC that crosses the habenula perforata, the small perforations at the distal edge of the osseus spiral laminal (OSL) and then become myelinated by Schwann cells. The auditory nerve heminodes are formed at the junction between the SGN peripheral axon and the first Schwann cell, and contain Ankyrin-G (nodal marker, in red) and Caspr (paranodal marker, in green). The nodes of Ranvier, formed at the gap between two consecutive Schwann cells, are distributed along the SGN peripheral and central axons. In rodents, SGN somas are also wrapped in myelin sheaths produced by satellite glial cells. Created in BioRender. Cassinotti, L. (2026) https://BioRender.com/yang2it

Many patients who report difficulty understanding speech in background noise have normal audiometric thresholds (3), a condition now frequently referred as “hidden” hearing loss (HHL) (4). In animal models, HHL is characterized by normal auditory thresholds accompanied by reduced suprathreshold amplitude of the auditory nerve (AN) compound action potential, and is reflected in decreased auditory brainstem response (ABR) peak I amplitudes (3). Numerous studies have demonstrated that noise exposure and aging can cause IHC synaptopathy, the loss of synapses between IHCs and SGNs, without hair cells (HCs) loss or persistent ABR threshold elevations, thereby causing HHL (5–9). For some years, these findings, together with evidence of age-related cochlear synaptopathy in humans (9), led the auditory research community to think of IHC synaptopathy as the sole mechanism of HHL (3).

That view has since broadened by our work showing that transient ablation of cochlear Schwann cells in young mature mice results in permanent HHL with intact IHC–SGN synapses, and that the structural correlate in that case is not myelin thickness, which recovers completely, but the persistent disorganization of the heminodes formed by the first myelinating Schwann cells near the IHCs (10). More recently, we showed that a mouse model of Charcot-Marie-Tooth type 1A (CMT1A), the most common hereditary peripheral neuropathy (11), has the same functional signature heminodal disarray, together with small-caliber AN fibers hypermyelination and a small degree of IHC-SGN synapse loss (12). Importantly, these two HHL models caused by myelinopathy also have longer ABR peak I latencies, a feature not present in HHL caused by IHC synaptopathy. Therefore, the presence or absence of prolonged ABR peak I latency distinguishes myelin-based from synapse-based HHL.

Based on computational, electrophysiological, and immunohistochemical findings, we and others have proposed that AN heminodes are the SGN action potential initiation site (13–16), and the structure whose position and molecular composition determine the amplitude and timing of the compound action potential. Studies in rat and mouse cochlea showed that heminode assembly is an elaborate process. Their localization within the terminal ∼20 µm of the myelinated axon and the clustering of their ion channels, including Kv1.1, emerge over the period surrounding hearing onset (16, 17). Before that, nodal proteins and ion channels are scattered across a substantially wider span from the habenula perforata. Notably, the heminodes that fail to reform after transient demyelination resemble this immature configuration (10), suggesting that signals required to build the mature spike-initiation site during development are absent later or that the mature cochlea contains molecules that inhibit proper heminode regeneration. However, the identity of those signals is unknown.

Neuregulin 1 (NRG1) signaling through ErbB receptors is a strong candidate to regulate heminode development. In peripheral nerves, axonal NRG1 instructs Schwann cell myelination, and the level of ErbB signaling sets both myelin thickness and internode length, with loss of signaling producing hypomyelination, reduced expression of peripheral myelin protein 22 (Pmp22), myelin protein zero (Mpz), and myelin basic protein (Mbp), and slowed nerve conduction velocity (18). However, whether ErbB signaling in myelinating glia is required for AN myelination and heminode formation has not been assessed.

Here, we addressed this gap in knowledge using a transgenic mouse line that expresses a dominant-negative ErbB4 receptor under the control of the 2′,3′-cyclic nucleotide 3′-phosphodiesterase (CNP) promoter (CNP-DN-ErbB4), which inhibits ErbB signaling in myelinating glia from early postnatal development (18). We show that, like in the sciatic nerve, these mice have reduced inner ear expression of Pmp22, Mpz, and Mbp, and thinner AN myelin. Importantly, the mutant mice have normal hearing thresholds, but their suprathreshold ABR peak I amplitudes are reduced and latencies prolonged at low-to-mid frequencies, the functional signature of HHL due to myelinopathy. These deficits occur without HC loss, without IHC–SGN synapse loss, and without changes in myelinated axon density or caliber. The only structural alterations that correlate with the above-described phenotypes are mild hypomyelination and disorganization of the AN heminodes, with nodal domains displaced from the habenula perforata and ectopic nodal structures in the adjacent segment. Thus, both attenuating ErbB signaling during development, which decreases Pmp22 expression and results in hypomyelination, and increasing Pmp22 dosage in the CMT1A mouse model, which results in hypermyelination, converge on the same heminodal defect and the same auditory phenotype. This indicates that the position of the spike-initiation site, rather than myelin thickness per se, is the proximate determinant of AN synchrony. These results identify developmental Schwann cell ErbB signaling as a requirement for normal suprathreshold hearing and place developmental myelin disorders among the candidate substrates of HHL, a group of conditions in which sensitive measures of AN function may reveal deficits invisible to standard audiometry.

## RESULTS

### Disruption of Schwann cell ErbB signaling reduces key myelin genes expression in the inner ear

To determine if the CNP-DN-ErbB4 line could be useful in evaluating the roles of Schwann cell ErbB signaling in cochlear myelination, we first examined transgene expression by RT-PCR. DN-ErbB4 mRNA is readily detected in inner ear tissue from CNP-DN-ErbB4 mice and is absent from wild-type littermates (Figure 2, A and B). We then measured transcripts encoding major structural myelin proteins. Compared to wild-type littermates, CNP-DN-ErbB4 inner ears have reduced expression of the peripheral myelin genes *Pmp22* and *Mpz*; and *Mbp,* which is expressed by both central and peripheral myelinating glia (Figure 2C). These reductions parallel those we previously found in the sciatic nerve of this line and those in other models of attenuated NRG1–ErbB signaling (18, 19), showing that this pathway is required for normal expression of the peripheral myelination program in the inner ear.

**Figure 2.**
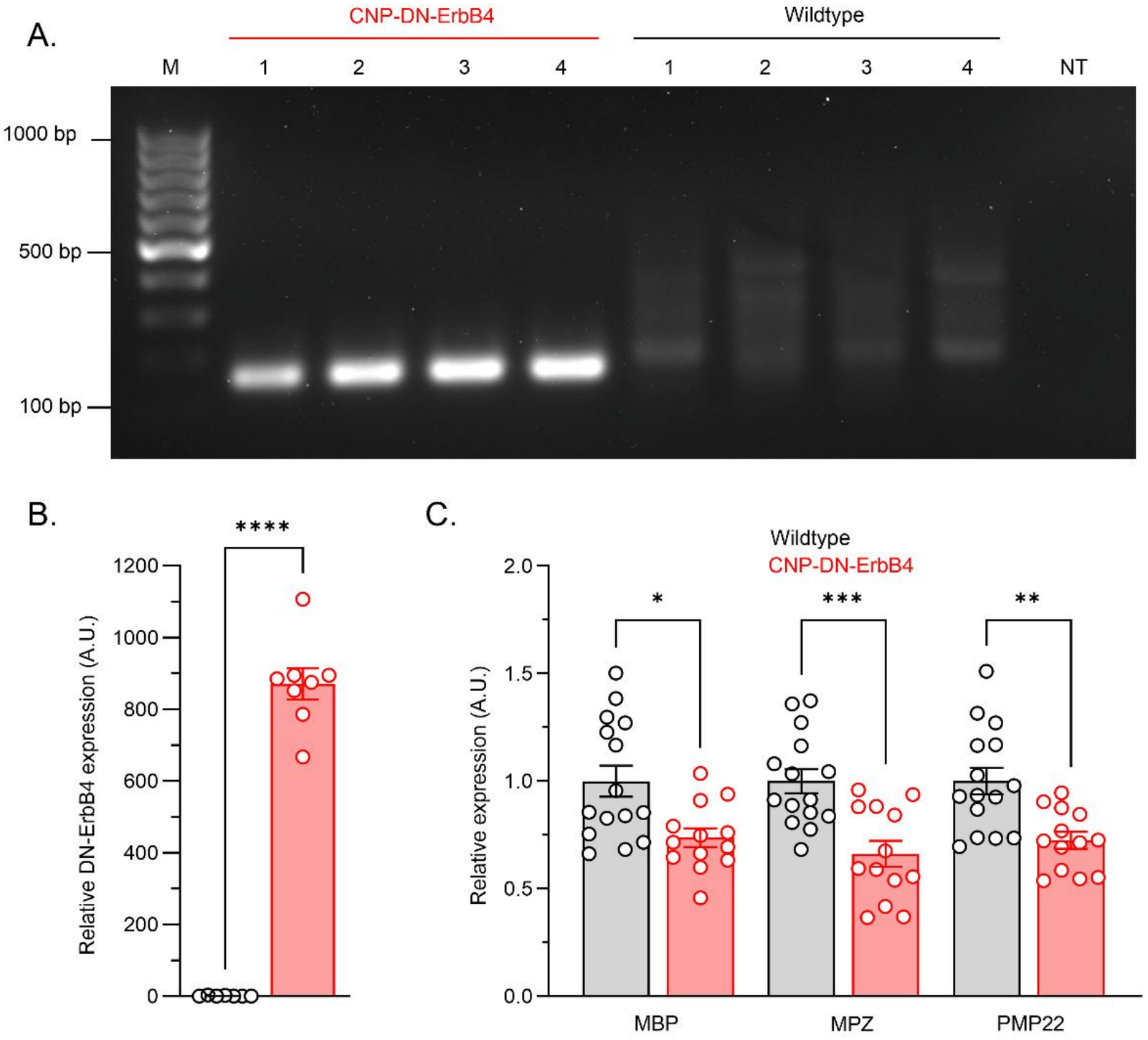
Inner ears of CNP-DN-ErbB4 mice express the DN-ErbB4 transgene and have reduced expression of key peripheral myelin genes. **A-B.** RT-qPCR for DN-ErbB4 shows the transgene is expressed in inner ear tissue from CNP-DN-ErbB4 mice and is absent from wild-type littermates. NT = no template control. CNP-DN-ErbB4 n = 4; wild-type n = 4. **C.** RT-qPCR of inner ear mRNA shows reduction in expression of three major structural myelin genes. Compared to wild-type littermates, CNP-DN-ErbB4 inner ears have reduced expression of Mbp, Mpz and Pmp22. Wild-type n = 15; CNP-DN-ErbB4 n = 13. * p < 0.05; ** p < 0.01; *** p < 0.001, **** p < 0.0001 by unpaired t-test. Data are expressed as mean ± SEM.

### CNP-DN-ErbB4 mice have hypomyelinated auditory nerve fibers with normal axon density and caliber

Since loss of Schwann cell ErbB signaling results in sciatic nerve hypomyelination (18), we examined the morphology of AN fibers within the OSL (see Figure 1), a region myelinated exclusively by Schwann cells, by transmission electron microscopy. We focused this analysis on the mid-cochlear region (16 kHz; Figure 3A), one of the most sound-sensitive parts of the mouse cochlea. The images show that AN fibers in CNP-DN-ErbB4 mice are myelinated but with visibly thinner sheaths than in wild-type littermates, and quantification confirmed a higher g-ratio in mutants (Figure 3B). This hypomyelination is not secondary to a change in the axons themselves, i.e.; myelinated axon density is unchanged (Figure 3C), as is the distribution of axon diameters (Figure 3D). Plotting g-ratio against axon diameter for individual fibers (Figure 3E) shows that the distribution is shifted upward across the diameter range without significant alterations in the slope (wild-type: Y = 0.11X + 0.47; CNP-DN-ErbB4: Y = 0.11X + 0.52). Importantly, the direction of this phenotype is opposite to that of CMT1A, in which small caliber AN fibers are hypermyelinated and axon caliber and number are modestly reduced (12). Thus, CNP-DN-ErbB4 mice provide a myelin-thinning counterpart to CMT1A that spares the axonal compartment.

**Figure 3.**
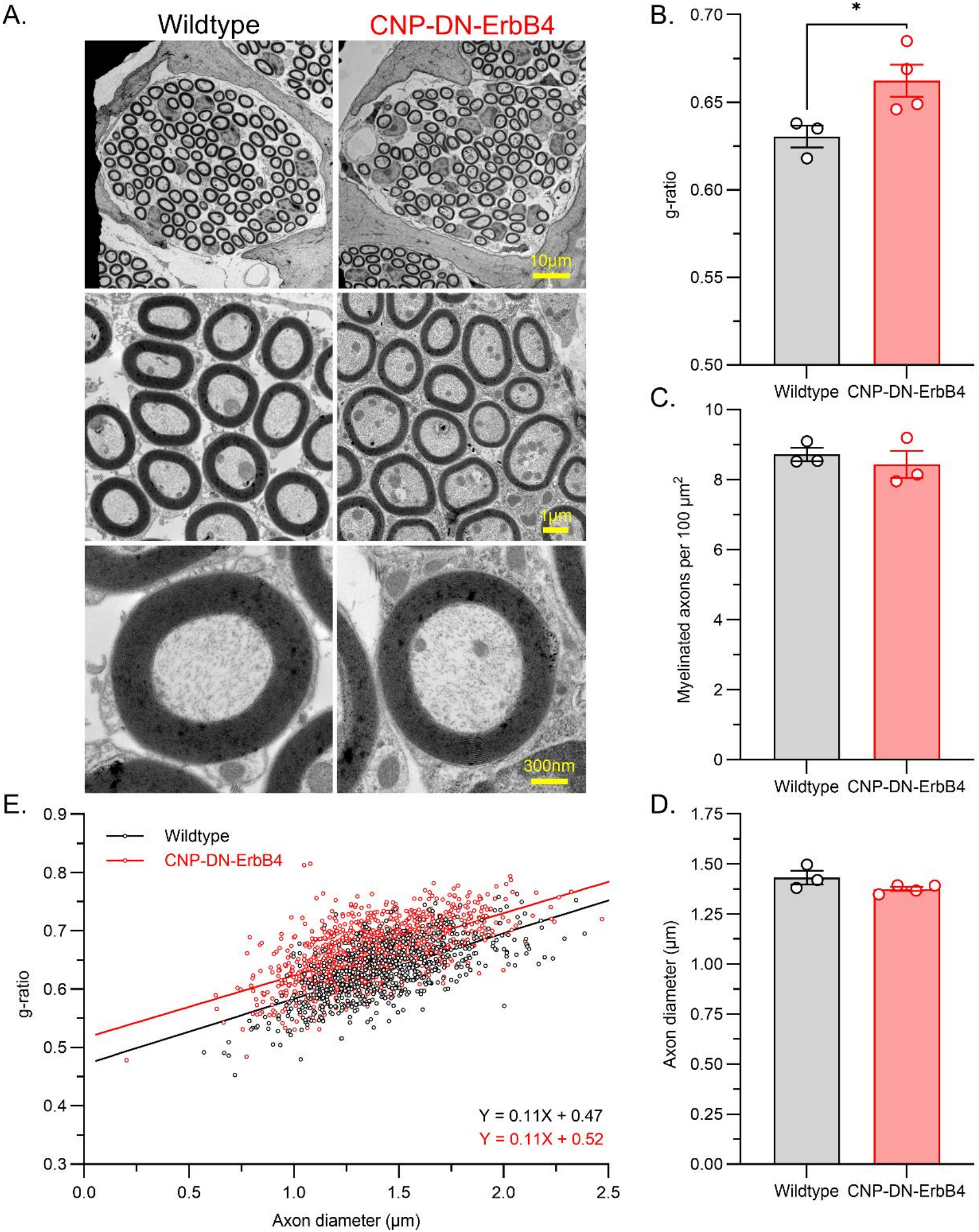
CNP-DN-ErbB4 mice have auditory nerve hypomyelination. **A.** Representative electron micrographs of sections through the osseous spiral lamina showing: an axon bundle (top), a high magnification image of the axons (middle), and an individual axon image (bottom) of wildtype (left) and CNP-DN-ErbB4 mice (right). **B.** AN fibers in CNP-DN-ErbB4 mice are hypomyelinated compared with wild-type littermates. **C-D.** Myelinated axon density is unchanged as is the distribution of axon diameters. **E.** Plotting g-ratio against axon diameter for individual fibers shows that the mutant relationship is shifted upward across the diameter range without significant alterations in the slope. Wild-type: Y = 0.11X + 0.47; CNP-DN-ErbB4: Y = 0.11X + 0.52. Wild-type n = 3; CNP-DN-ErbB4 n = 4.; * p < 0.05 by unpaired t-test. Data are expressed as mean ± SEM.

### CNP-DN-ErbB4 mice have normal auditory thresholds, but reduced ABR peak I amplitudes and prolonged latencies

Auditory function tests in 3-month-old mutant mice revealed that ABR and DPOAE thresholds are indistinguishable from those of wild type controls (Figure 4, A and B). In contrast, suprathreshold ABR peak I amplitudes, representing the summed activity of the SGNs, are significantly reduced at low-to-mid frequencies (5.6–16 kHz) (Figure 4, C and E), accompanied by prolonged peak I latencies (Figure 4D). This combination of normal hearing sensitivity with impaired neural activation matches the functional definition of HHL and resembles deficits reported in adult models of demyelination and CMT1A (10, 12).

**Figure 4.**
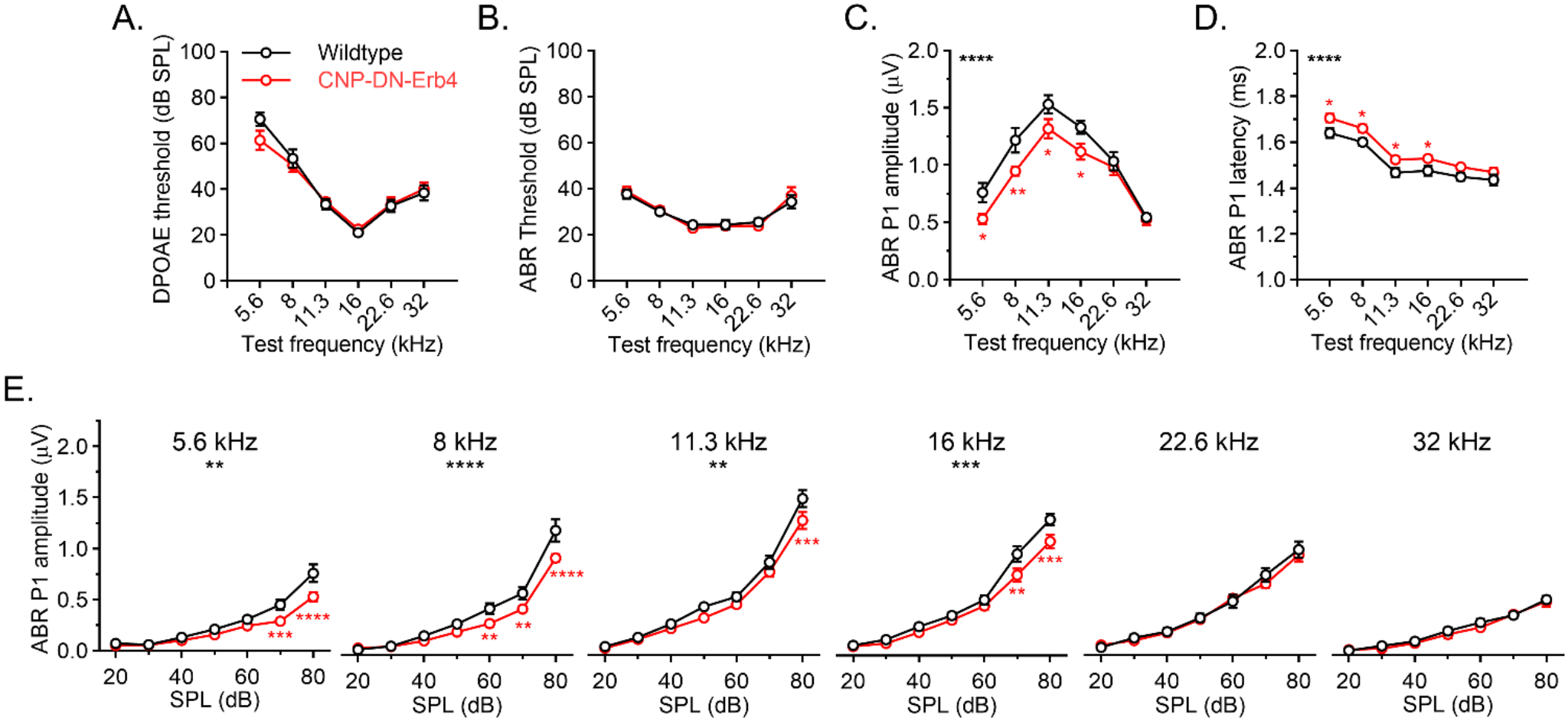
CNP-DN-ErbB4 mice have hidden hearing loss. **A.** DPOAE thresholds in 3-month-old mutant mice are indistinguishable from those of wild-type littermates. **B.** Compared to wild-type mice, ABR thresholds are unchanged in CNP-DN-ErbB4 mice. **C-E.** Suprathreshold ABR peak I amplitudes are significantly reduced at low-to-mid frequencies (5.6–16 kHz) accompanied by prolonged peak I latencies. ABR peak I amplitudes and latencies were measured at suprathreshold levels (80 dB SPL).Wildtype, n = 9; CNP-DN-ErbB4, n = 14. *** p < 0.001, **** p < 0.0001 by two-way ANOVA, followed by Tukey’s multiple-comparison test. Data are expressed as mean ± SEM.

### Hidden hearing loss in CNP-DN-ErbB4 mice occurs without inner hair cell or IHC-SGN synapse loss

To evaluate the potential contribution of IHC or synaptic loss to these functional deficits, we quantified IHC survival and IHC-SGN synaptic density in 4-month-old mice. IHC numbers do not differ between genotypes at any cochlear location (Figure 5, A and C). Immunolabeling for the presynaptic ribbon marker CtBP2 and the postsynaptic receptor marker GluR2 shows that paired synaptic puncta per IHC (see Figure 1) are also unchanged across the cochlear spiral, including the 5.6-16 kHz region in which peak I amplitudes are reduced (Figure 5, A and B).

**Figure 5.**
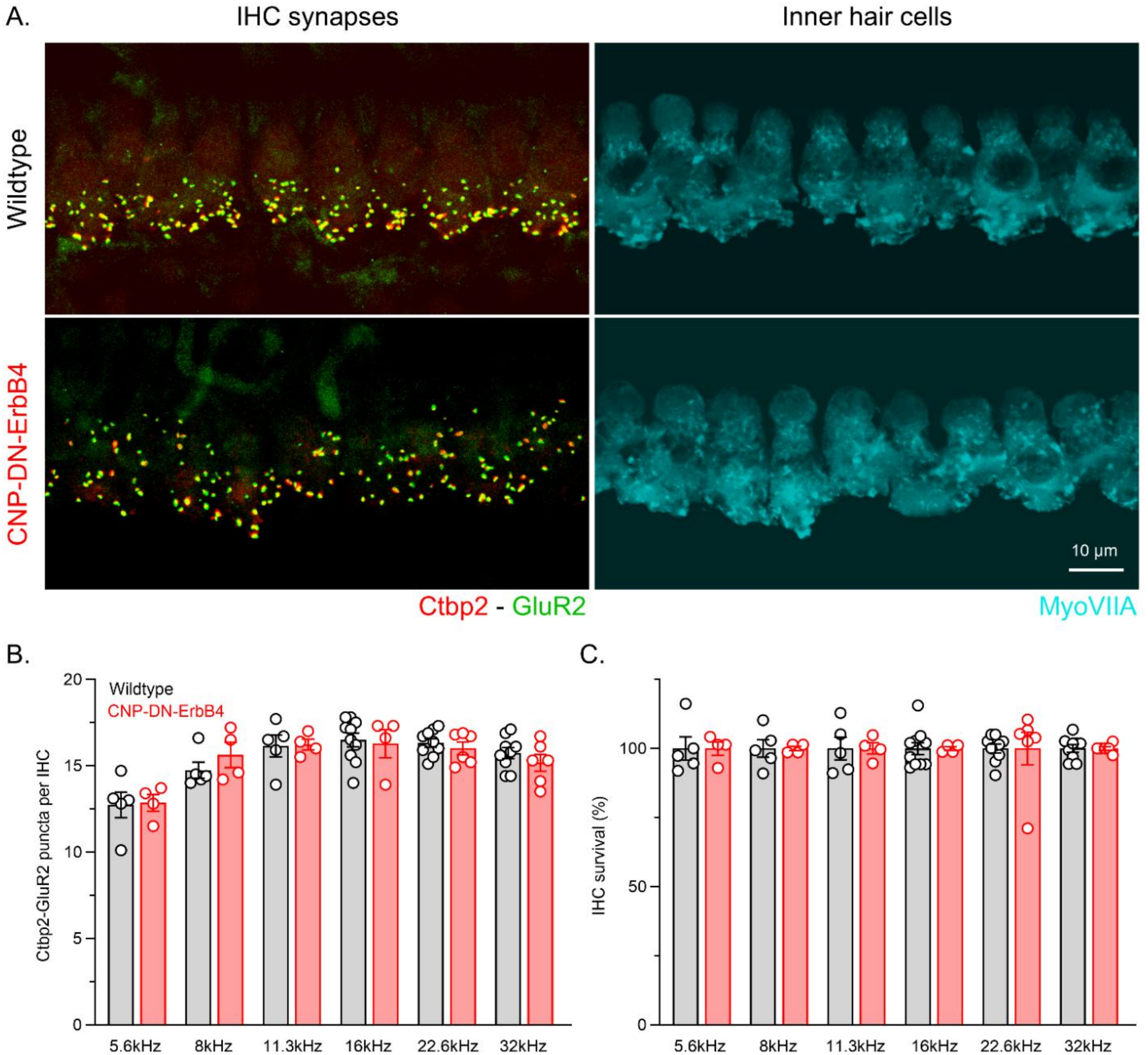
Hidden hearing loss in CNP-DN-ErbB4 mice occurs without inner hair cell or IHC–SGN synapse loss. **A.** Representative confocal images of IHC-SGN synapses (left) and inner hair cells (right) of wildtype (top) and CNP-DN-ErbB4 (bottom) mice. Cochleae were immunolabeled with MyoVIIa (inner hair cells), Ctbp2 (pre-synaptic ribbons) and GluR2 (post-synaptic receptor patches). **B.** Compared to wild-type mice, paired Ctbp2-GluR2 synaptic puncta per IHC is unchanged across the cochlear spiral of CNP-DN-ErbB4 mice. **C.** IHC numbers do not differ between genotypes at any cochlear location. Wildtype, n = 5-10; CNP-DN-ErbB4, n = 4-6. No significant differences were found when analyzing IHCs or IHC-SGNs. synapse density at each individual frequency by unpaired t-test. Data are expressed as mean ± SEM.

### Auditory nerve heminodes are disorganized in CNP-DN-ErbB4 mice

Since our previous studies suggested that reduced amplitude with prolonged latency indicates loss of firing synchrony rather than loss of afferent input, and because heminodal disorganization is the structural correlate of this functional phenotype in both adult transient demyelination and CMT1A (10, 12), we examined nodal organization at the habenula perforata (see Figure 1). Cochlear wholemounts from 4-month-old mice were immunolabeled for the nodal scaffold Ankyrin-G (AnkG), and the paranodal protein Caspr to visualize heminodes and nodes of Ranvier (Figure 1 and Figure 6, A and C).

**Figure 6.**
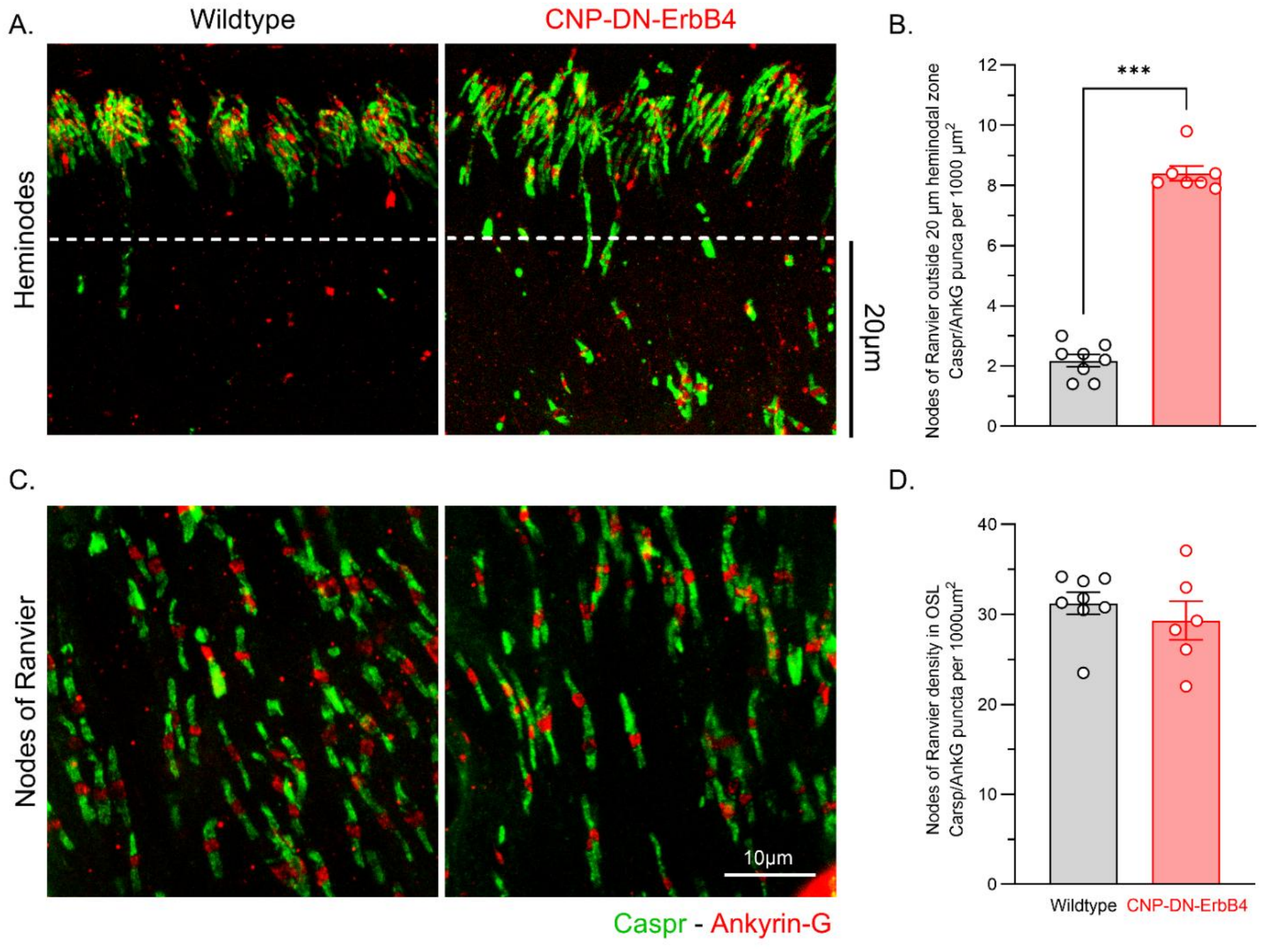
Auditory nerve heminodes are disrupted in CNP-DN-ErbB4 mice. A-C. Representative images showing heminodes (top) and nodes of Ranvier (bottom) in wildtype (left) and CNP-DN-ErbB4 mice (right) at 4 months of age. Heminodes are disrupted in the mutant mice compared with their wild-type littermates. **B.** Quantification of nodes of Ranvier in the 20 µm area below the heminodal zone shows an increased number of node-like structures in the mutants. **D.** No changes were observed in the OSL zone. Tissues were immunostained for paranodes (Caspr, in green) and nodes of Ranvier (Ankyrin-G, in red). Wildtype, n = 8; CNP-DN-ErbB4, n = 6-7. *** p < 0.001 by Mann-Whitney test. Data are expressed as mean ± SEM.

In wild-type cochleae, heminodal AnkG and Caspr labeling are tightly clustered within the first 20 µm of the myelinated axon adjacent to the IHCs (heminodal zone), while only a few sparse nodes of Ranvier localize to the following 20 µm of the peripheral segment (Figure 6A). In CNP-DN-ErbB4 cochleae this organization is disrupted (Figure 6A). AnkG/Caspr positive domains are less clustered and lie farther from the habenula perforata than in controls. In addition, the number of nodal-like AnkG/Caspr structures within the 20 µm segment proximal to the heminode zone is increased (Figure 6B), whereas overall node of Ranvier density along the AN within the OSL is unchanged (Figure 6, C and D), indicating that internode length along the AN is broadly preserved. The disrupted heminodal structures of CNP-DN-ErbB4 mice resemble the immature configuration described in rodents before hearing onset (16, 17), suggesting arrested development rather than heminodal degeneration. Together with the preserved axon density and caliber (Figure 3, C and D), and normal ABR and DPOAE thresholds (Figure 4, A and B), these results indicate that the HHL of CNP-DN-ErbB4 mice cannot be attributed to loss of HCs, loss of afferent synapses, or loss of AN fibers. Among the structures we examined, the disrupted heminodes and mildly thinner myelin are the only ones altered in register with the functional deficit.

## DISCUSSION

Peripheral myelin sets the speed and synchrony of action potential conduction, and myelin pathology underlies a large class of peripheral neuropathies (20–22). Here we show that attenuating NRG1-ErbB signaling in myelinating Schwann cells during development produces mild hypomyelination and heminodes disruption in the AN. We also show that these animals have HHL, i.e., normal ABR and DPOAE thresholds with reduced ABR peak I amplitudes and prolonged peak I latencies, in the absence of IHC loss, IHC–SGN synapse loss, or AN fiber loss. Because reduced NRG1-ErbB signaling thins AN myelin while Pmp22 overexpression in CMT1A thickens it on small-caliber fibers (12), these two models represent opposite perturbations of the myelination program that nonetheless converge on the same heminodal defect and the same auditory phenotype. This convergence argues that the determinant of AN synchrony is not myelin thickness itself but the position and organization of the spike-initiation site that myelination establishes.

### Developmental NRG1-ErbB signaling is required for normal heminode assembly

Heminodal maturation is a late event in cochlear development; positional clustering within the terminal ∼20 µm and acquisition of the mature channel complement occur around the onset of hearing (16, 17). Two observations suggest that a developmentally restricted signal is required. First, heminodes that fail to reform after adult Schwann cell ablation resemble the immature, widely distributed configuration (10). Second, this failure is specific to the habenula perforata region, nodes of Ranvier along the AN regenerate normally in that model, implying a local requirement rather than a general defect in axoglial signaling. Our findings identify Schwann cell ErbB signaling as a pathway required for this process: when it is attenuated from early postnatal life, heminodes never adopt their mature position, and the resulting distribution resembles the pre-hearing-onset arrangement rather than a degenerative disarray.

Mechanistically, heminodal position is plausibly set by the length of the first internode, and NRG1–ErbB signaling controls internode length in peripheral nerves (18). Thus, it is possible that reduced ErbB signaling disrupts the heminodal organization by mis-specifying terminal Schwann cell internode length, while *Pmp22* overdosage does so through a different route; in both cases the shared endpoint is a disorganized spike-initiation site. The observation that overall node of Ranvier density along the AN is preserved in the CNP-DN-ErbB4 mutants, as it is in CMT1A (12), indicates that the overall internode length is not uniformly altered, and points to the terminal Schwann cell as a specialization with distinct signaling requirements, a possibility that could be tested directly by eventually measuring first-internode length in this model.

### Heminodal position determines auditory nerve synchrony

The three AN myelinopathy models we have examined until now, transient demyelination (10), CMT1A (12), and CNP-DN-ErbB4, share some but not all phenotypes (Table 1). Myelin thickness is normal in the transient demyelination, increased in CMT1A, and decreased in the CNP-DN-ErbB4, yet all three share heminodal disorganization and the same functional signature. Moreover, the observation that CNP-DN-ErbB4 mice and those with transient demyelination lack the mild axonal and synaptic loss present in CMT1A provides the most direct evidence to date that heminodal disorganization is sufficient to reduce and delay sound-evoked AN output without any loss of afferent input.

**Table 1.** Comparison of three mouse models of auditory nerve myelinopathy.

|  | **Transient Schwann cell ablation (7)** | **CMT1A (9)** | **CNP-DN-ErbB4** <sup>A</sup> |
|---|---|---|---|
| Insult | Acute glial loss, adult | PMP22 overexpression | **Reduced glial ErbB signaling, developmental** |
| Myelin thickness | Normal | Increased on small caliber fibers | **Reduced** |
| Axon density/caliber | Normal | Modestly reduced | **Normal** |
| IHC–SGN synapses | Normal | Modestly reduced | **Normal** |
| Heminodes | Disorganized * | Disorganized * | **Disorganized** \* |
| ABR peak I amplitude/latency<sup>B</sup> | ↓/↑ * | ↓/↑ * | **↓/↑** \* |
| Auditory phenotype<sup>C</sup> | HHL * | HHL * | **HHL** \* |

<sup>A</sup> Present study. CNP-DN-ErbB4 mice express a dominant-negative ErbB4 receptor under the control of the CNP promoter in myelinating glia. Bold text indicates findings in this model and \* shows common features in all three models. <sup>B</sup> ↓, decreased ABR peak I amplitude; ↑, prolonged ABR peak I latency. <sup>C</sup> Hidden hearing loss (HHL) is defined by normal audiometric thresholds with reduced suprathreshold amplitude of the sound-evoked auditory nerve compound action potential. Abbreviations: ABR, auditory brainstem response; CMT1A, Charcot-Marie-Tooth type 1A; HHL, hidden hearing loss; IHC, inner hair cell; SGN, spiral ganglion neuron; PMP22, peripheral myelin protein 22.

ABR and DPOAE thresholds remain normal in the three models, consistent with the lack of HC loss or dysfunction. In contrast, ABR peak I amplitude and latency, which depend on the synchrony with which SGNs fire, are similarly altered in all of them. A displaced or immature heminode would be predicted to increase spike latency variance and, per our computational modeling of myelinopathy-induced HHL (14), to produce outright spike generation failure in a fraction of fibers. Both effects reduce peak I amplitude while sparing threshold. However, our data does not discriminate against these possibilities. Reduced peak I amplitude could reflect fewer fibers firing, reduced firing rate, or increased spike-timing jitter across the population. Prolonged peak I latency and preserved afferent anatomy favor a timing-based account, but single-unit or compound AN recordings, first-spike latency variance, and forward-masking recovery would be needed to establish it.

### Hidden hearing loss without synaptopathy

Our findings add to the evidence that HHL is a phenotype with more than one substrate. Other indications come from the noise exposure literature, i.e.; synaptopathic noise reduces ABR peak I amplitude without prolonging latency and without disturbing heminodes (3, 5), while all three myelinopathy models show both amplitude reduction and latency prolongation. Peak I latency, measurable in humans, therefore has value as a candidate clinical discriminator between synaptopathic and myelinopathic HHL.

### Clinical implications

People with normal audiograms that struggle to understand speech in noisy environments are likely to suffer from HHL, however a validated and reliable HHL clinical test does not exist (3). Our data indicate that myelinopathy and heminodal disruption, key determinants of AN synchrony, lead to HHL. Our studies predict that patients with these pathologies will show normal audiometric thresholds but present with reduced ABR wave I amplitudes, longer wave I latencies, and poor speech in noise performance like those reported by Choi et al. (23, 24). Therefore, we propose that evaluating these parameters in populations with hereditary or acquired myelin disorders will help to design robust HHL clinical tests. Finally, because the HHL caused by myelinopathy arises from a disrupted rather than absent spike-initiation site, interventions that promote heminodal reorganization, rather than remyelination per se, may be the relevant therapeutic target.

## Methods

### Sex as a biological variable

Our study examined male and female animals, and sex was not considered as a biological variable.

### Animals

CNP-DN-ErbB4 transgenic mice (18) expressing a dominant-negative ErbB4 receptor in myelinating glia were kept on an FVB/N genetic background and bred to generate hemizygous transgenic and wild-type littermates for analysis. Genotyping was performed on tail DNA from wild-type and CNP-DN-ErbB4 mice at weaning and at the end of experiments using PCR-based assays specific for the DN-ErbB4 transgene. The following pairs of primers were used: CNP-DN-ErbB4: F: 5’ TGCTGAAGGAATGGTGTGC 3’; R: 5’ CTTGTCGTCATCGTCTTTG 3’. Expression of the DN-ErbB4 FLAG transgene was also confirmed by RT-qPCR in the cochleae, using the following pairs of primers: F: 5’ GAGCCTTGAGAAGATTCTTG 3’; R: 5’ TGTCGTCATCGTCTTTGTAG 3’. Mice were housed under standard conditions with ad-libitum access to food and water and kept on a 12-hour light/dark cycle. All procedures were approved by the Institutional Animal Care and Use Committee of the University of Michigan and conformed to NIH guidelines.

### Auditory function tests

Auditory brainstem responses (ABRs) and distortion product otoacoustic emissions (DPOAEs) were recorded as previously described (12), with minor modifications. Briefly, 3-month-old mice were anesthetized with mix of ketamine (100 mg/kg) and xylazine (20 mg/kg) injected intraperitonially and placed on a temperature-controlled sound-proof booth to support body temperature. For ABR recordings, subdermal needle electrodes were inserted at the vertex (recording), behind the left pinna (reference), and at the base of the tail (ground). Acoustic stimuli consisted of 5ms tone pips (0.5ms rise–fall, cos² envelope) presented at log-spaced frequencies spanning 5.6 kHz to 32 kHz and intensities from 20 to 80 dB SPL in 5 dB steps. Responses were amplified, band-pass filtered (0.3–3 kHz), and averaged over 1,024 presentations with alternating polarity. ABR thresholds were defined as the lowest stimulus level eliciting a reproducible ABR peak I waveform. Peak I amplitudes and latencies were measured at suprathreshold levels (80 dB SPL).

DPOAEs were recorded using a closed acoustic system with two speakers and an in-ear microphone, as previously reported (12). Primary tones f1 and f2 (f2/f1 = 1.2) were presented with L2 = L1 − 10 dB, and the 2f1–f2 distortion product was measured across 5.6 kHz to 32 kHz and levels from 20 to 80 dB SPL. DPOAE thresholds were defined as the lowest f1 level at which the 2f1–f2 response exceeded the noise floor by a predefined criterion.

### RT-qPCR analysis of myelin-related gene expression

Cochleae were rapidly dissected, and total RNA was isolated using RNA extraction kit, Qiazol Reagent (RNeasy mini kit; Qiagen, Germany), and DNase treatment was performed (RNase-free; Qiagen). The complementary DNA was synthesized from 400ng total RNA, using iScript cDNA synthesis kit (Bio-Rad, #1708891), according to the manufacturers’ protocol. Quantitative RT-PCR was performed on a CFX-96 Bio-Rad reverse transcription polymerase chain reaction detection system (Hercules, CA) using iTaq Universal SYBR® Green supermix (Bio-Rad, # 172-5121) and primer pairs were synthesized by IDT (Coralville, IA). All samples and standard curves were run in triplicate. Water instead of complementary DNA was used as a negative control. The mRNA expression in transgenic versus control mice was determined by a comparative cycle threshold (Ct) method and relative gene copy number was calculated as normalized gene expression, defined as described previously (Stankovic & Corfas, 2003). Ribosomal protein L19 (RPL19) was used as a housekeeping gene. The following specific oligo primers were used for the target genes: *Rpl*19, F: 5’ ACCTGGATGAGAAGGATGAG 3’; R: 5’ ACCTTCAGGTACAGGCTGTG 3’; *Mbp*, F: 5’ ATCCAAGTACCTGGCCACAG 3’; R: 5’ CCTGTCACCGCTAAAGAAGC 3’; *Mpz*, F 5’ ACCAGACATAGTGGGCAAGACCTC 3’; R: 5’ AAGAGCAACAGCAGCAACAGCACC 3’; and *Pmp22*, F; 5’ GCTCTGTTCCTGTTCTTCTGCCAG 3’; R, 5’ CACTGTGCCTCACTGTGTAGATGG 3’. Changes in mRNA expression were calculated as relative expression (arbitrary units) respective to the wild-type group.

### Transmission electron microscopy

For ultrastructural analysis of myelinated AN fibers, mice were anesthetized and perfused transcardially with a fixative containing 1.25% paraformaldehyde, 2.5% glutaraldehyde, and 100 mM cacodylate buffer. Otic capsules were dissected, post-fixed in the same fixative overnight at 4°C. washed in PBS and placed in 1% osmium tetroxide. Then samples were decalcified in 5% EDTA, dehydrated through graded ethanol, and embedded in araldite resin. Semi-thin sections (1 µm) were cut through the osseous spiral lamina at the mid-cochlear region, stained with toluidine blue, and used to estimate myelinated axon density. Ultra-thin sections (70 nm) were collected on grids, stained with 6% uranyl acetate and 4.4% lead citrate, and examined with a JEOL 1400-plus electron transmission electron microscope (JEOL USA). Multiple nonoverlapping regions of the AN fiber cross-sections were imaged at 600×, 3,000×, and 10,000× magnification. The circumferences of each axon and axon + myelin sheath were measured using ImageJ software g-ratio plugin (version 1.54g, NIH) on 3,000× magnification images. The g-ratios were calculated as g-ratio = (axon area)/(axon area + myelin sheath area). Axon diameters were calculated using the same software. Axons with circularity (4 × π × area/perimeter^2^) under 0.6 were excluded from analysis. All electron microscopy images are representative of 3-4 individual mice per group.

### Immunostaining and confocal imaging

Inner ear tissues from 4-month-old CNP-DN-ErbB4 and wild-type control mice were dissected and fixed in 4% paraformaldehyde in 0.01M phosphate-buffered saline (PBS) for 2 hours at room temperature, followed by decalcification in 5% EDTA at 4°C for 5 days. Then, cochlear tissues were microdissected and permeabilized by freeze-thawing in 30% sucrose in PBS. The microdissected tissues were incubated in blocking buffer containing 5% normal goat serum and 0.3% Triton X-100 in PBS for 1 hour. Tissues were then incubated in primary antibodies (diluted in 1% normal goat serum and 0.3% Triton X-100 in PBS) at 37°C overnight. Tissues were then incubated with proper Alexa Fluor–conjugated fluorescent secondary antibodies (Invitrogen; 1:1,000 diluted in 1% normal goat serum and 0.3% Triton X-100 in PBS) for 1 hour at room temperature. The primary and secondary antibodies used in this study are described below. The tissues were mounted on microscope slides in ProLong Diamond Antifade Mountant (Thermo Fisher Scientific). All pieces of each cochlea were imaged at low power (10× magnification) to convert cochlear locations into frequency (tonotopic mapping) using a custom plug-in to ImageJ (1.54g NIH) available at the website of the Eaton-Peabody Laboratories (EPL). Confocal Z stacks of cochlear tissues were taken using a Leica SP8 confocal microscope.

Nodes of Ranvier and heminodes analysis: For nodes of Ranvier and heminodes staining, anti-Caspr (paranodes) (NeuroMab, clone K65/35; 1:1,000) and anti-Ankyrin-G (nodes) (gift from Paul Jenkins laboratory, Department of Pharmacology, University of Michigan; 1:500) primary antibodies were used. Secondary antibodies: AF488 IgG1 [A-21121], AF568 [A11036].

Cochlear tissues from the ∼16 kHz region were used for further analyses. Nodes of Ranvier and heminodal structure Z stacks (0.3 μm step size) were taken under 63× (+4.61× optical zoom) at the ∼16 kHz cochlear region (1 Z stack per individual animal). ImageJ/Fiji software (version 1.54g, NIH) was used for Z stack processing and quantification of nodes presence either in the 20 μm below the heminodal zone or in the OSL lamina region. For nodes quantification, the number of nodes in each sample was counted manually using an ImageJ/Fiji software multipoint counter tool.

Inner hair cells and IHC-SGN synapse analysis: For HCs and IHC-SGN synapses, anti-Ctbp2 (BD Biosciences, 612044; 1:200), anti-GluR2 (MilliporeSigma, MAB397; 1:1,000), and anti-MyoVIIa (Proteus Biosciences, 25-6790; 1:100) were used. Secondary antibodies: AF488 IgG2a [A-21131]; AF568 IgG1 [A-21124]; and AF647 IgG [A-21244]).

Z stacks (0.3 μm step size) for IHC and IHC synapse counts were taken under 63× (+2.4× optical zoom) magnification spanning the entire IHC height to ensure all synapses were imaged. Imaging and analyses of cochlear IHCs and synapses were performed as previously described in (12). Briefly, ImageJ/Fiji software (version 1.54g, NIH) was used for image processing and quantification. One cochlea from each animal was imaged for each experiment, with 3 adjacent Z stacks acquired at each specific cochlear region. The number of IHCs at specific cochlear regions in each animal was determined based on the MyoVIIa channel and counted manually using ImageJ/Fiji software multipoint counter tool. For synapse counts, CtBP2-GluR2 puncta in each image stack were also captured and counted manually using ImageJ/Fiji software multipoint counter tool. Synaptic counts of each Z stack were divided by the number of IHCs, which could be visualized by staining of MyoVIIa antibody. Each individual image usually contained 8–10 IHCs.

### Statistical analysis

Graphics and statistical tests were performed using GraphPad Prism version 11.0.2 (92) for Windows (GraphPad Software, www.graphpad.com). Data sets with normal distributions were analyzed with parametric tests while nonparametric tests were used for sets that did not conform to normality criteria. DN-ErbB4 and myelin genes expression levels between CNP-DNErbB4 and wild-type mice were analyzed two-tailed unpaired t-test. We used two-way ANOVA, followed by Tukey’s multiple-comparison test to compare either DPOAE thresholds, ABR thresholds, ABR peak I amplitudes, or latencies between CNP-DN-ErbB4 and wild-type mice. Quantification of myelinated axon densities, axon diameters and g-ratios were analyzed by two-tailed unpaired t-test. Simple linear regression of axon diameters versus g-ratios and statistical differences among slopes were obtained with GraphPad Prism. Quantification of nodal density in either the 20 μm below the heminodal area or in the OSL region were analyzed by Mann-Whitney test. Quantification of IHCs and IHC-SGNs synapse density at each individual frequency region was analyzed by two-tailed unpaired t-test. P < 0.05 was considered as statistically significant.

### Data availability statement

Values for all data points in graphs are reported in the Supporting Data Values file.

## Manuscript information

### Author contributions

LRC and GC designed the research studies. LRC and BCB conducted experiments. LRC, BCB and ASD acquired data. LRC, BCB and GC analyzed data. LRC, BCB and GC wrote the manuscript.

### AI disclosures

During manuscript preparation, Perplexity (Perplexity AI, Inc., San Francisco, CA, USA) was used for language editing, structuring and terminological consistency (October 2026). No artificial intelligence tool was used to generate, modify or substitute data. All analytical decisions, numerical outputs and the final text were verified and approved by the authors. Figure 1 and the graphical abstract (BioRender. Cassinotti, L. (2027) https://BioRender.com/a00e8us) were created in BioRender with AI-assisted layout suggestions (October 29, 2026). The authors assume full responsibility for ensuring the integrity and accuracy of AI output presented in this article.

### Conflict of interest

GC was a scientific founder of Decibel Therapeutics, had equity interest in the company, and received compensation for consulting. The company was not involved in this study. GC is co-founder and CSO of RET Therapeutics and has equity interest in the company. The company was not involved in this study.

### Funding support

This work was supported by R01DC018500 (GC).

## Acknowledgments

We thank Dr. Yehoash Raphael for reviewing the manuscript. We thank Dr. David Kohrman for his generous help in the early studies. We thank Dr. Paul Jenkins for providing the Ankyrin-G antibody.

